# Ca^2+^ influx induces mitochondria-ER contact formation by MTCH1 to maintain Ca^2+^ homeostasis and cell viability

**DOI:** 10.64898/2026.12.15.774089

**Authors:** Kojiro Suda, Enaam Alghamdi, Saeko Aoyama-Ishiwatari, Koki Nakamura, Risa Ishida, Yohsuke Moriyama, Yusuke Hirabayashi, Keiko Kono

## Abstract

The crosstalk between mitochondria and the endoplasmic reticulum (ER) through mitochondria-ER contact sites (MERCS) is essential for cellular functions including lipid metabolism and Ca^2+^ signaling, and its disruption has been implicated in several pathological conditions including neurodegeneration and cancer. However, the molecular mechanisms underlying their formation and dynamics are not fully understood. Here, we show that excessive Ca^2+^ influx into cytosol induces MERCS formation. Ca^2+^ entering the cytosol is rapidly incorporated by the ER, followed by a gradual increase in mitochondrial Ca^2+^. The Ca^2+^ transport from the ER to mitochondria via MERCS was critical for maintaining cytosolic Ca^2+^ at the basal levels and cell survival after excessive Ca^2+^ influx. By proximity-based proteomics of MERCS, we identified that MTCH1, a mitochondrial outer membrane protein, mediates this Ca^2+^-induced MERCS formation. MTCH1 depletion impairs Ca^2+^-induced MERCS formation, ER-mitochondria Ca^2+^ transport, and leads to cytosolic Ca^2+^ overload and apoptosis. Altogether, our study highlights a previously unrecognized mechanism of MERCS regulation, Ca^2+^-induced MERCS by MTCH1, and its function in the cellular adaptation to excessive Ca^2+^ influx.

## Introduction

Organelle contact sites serve as crucial platforms for metabolite transfer and signal transduction between cellular compartments ^1,2^. Among these, mitochondria-ER contact sites (MERCS) facilitate multiple cellular functions, including lipid transfer, Ca^2+^ signaling, and autophagosome formation ^3–5^. The structural integrity and dynamics of MERCS are maintained by various tethering proteins, including MFN2, PTPIP51, VDAC, and FKBP8 in mitochondria, and VAPB, IP_3_R, and PDZD8 in the ER ^6–10^. Dysregulation of MERCS has been implicated in various pathological conditions including neurodegenerative diseases, cancer, and metabolic disorders ^4,11^. However, the molecular mechanisms underlying their assembly and disassembly, particularly in response to cellular stress conditions, are not fully understood.

Ca^2+^ functions as critical second messengers that regulate diverse cellular processes including fertilization, muscle contraction, and neurotransmitter release ^12,13^. Beyond these physiological responses, excessive Ca^2+^ influx leads to cellular dysfunction and cell death in several pathological conditions including hyperexcitation of neurons, plasma membrane damage by toxins or mechanical stress, and ischemia-reperfusion injury ^14–16^. However, the precise molecular mechanisms by which cells respond and adapt to excessive Ca^2+^ influx remain elusive.

Here, we show that excessive Ca^2+^ influx into cytosol triggers Ca^2+^ transport from the ER to mitochondria through Ca^2+^-induced MERCS formation. Ca^2+^-induced MERCS was essential for cellular Ca^2+^ homeostasis and survival during excessive Ca^2+^ influx. By proximity-based proteomic analysis, we identified MTCH1, a mitochondria outer membrane protein, as a MERCS localizing protein that regulates Ca^2+^-induced MERCS formation. MTCH1 was required for cellular survival after plasma membrane damage. This study reveals a previously uncharacterized mechanism of MERCS regulation and provides insights into cellular responses to excessive Ca^2+^ influx.

## Results

### Ca^2+^ influx into cells induces transient Ca^2+^ increase in cytosol and ER, and sustained Ca^2+^ increase in the mitochondria

To investigate the spatiotemporal Ca²⁺ dynamics during excessive Ca²⁺ influx, we visualized the Ca^2+^ levels in the cytosol, mitochondria and ER using genetically encoded Ca^2+^ indicators (jGCaMP7c, R-CEPIA4mt and G-CEPIA1er, respectively) after KCl treatment, which activates L-type voltage-gated Ca^2+^ channels via plasma membrane depolarization ^17,18^. We found that the Ca^2+^ levels increased immediately in cytosol, mitochondria and ER after the excessive Ca^2+^ influx. The cytosolic and ER Ca^2+^ levels returned to the basal level within 10 min, whereas mitochondrial Ca^2+^ levels increased steadily (Fig. 1a, b). The transient increases in cytosolic and ER Ca^2+^ levels and sustained increases in mitochondrial Ca^2+^ levels were also observed during 24-hour KCl treatment (Extended Data Fig. 1a). These Ca^2+^ changes were suppressed in low concentration Ca^2+^ medium, confirming their dependence on Ca^2+^ influx (Extended Data Fig. 1b). To exclude the possibility that these changes were attributable to osmotic stress, we treated cells with a medium in which KCl was replaced with NaCl (induces Ca²⁺ influx without causing osmotic stress), as well as with a sorbitol-containing medium (induces osmotic stress alone). While sorbitol induced only minimal Ca^2+^ changes, we found that replacing NaCl with KCl triggered Ca^2+^ increases in the ER and mitochondria at levels comparable to those induced by standard KCl treatment (Extended Data Fig. 2a and b), thereby excluding osmotic stress as the sole cause of the observed Ca^2+^ changes. Notably, we found that local ER Ca^2+^ levels were markedly elevated near the mitochondria-associated region (Fig. 1b). Furthermore, mitochondrial Ca^2+^ elevation happened slower than the ER Ca^2+^ spike (Fig. 1b). These results raised the possibility that the cytosolic Ca^2+^ was initially incorporated by the ER and then transported to mitochondria after excessive Ca^2+^ influx.

**Fig. 1.**
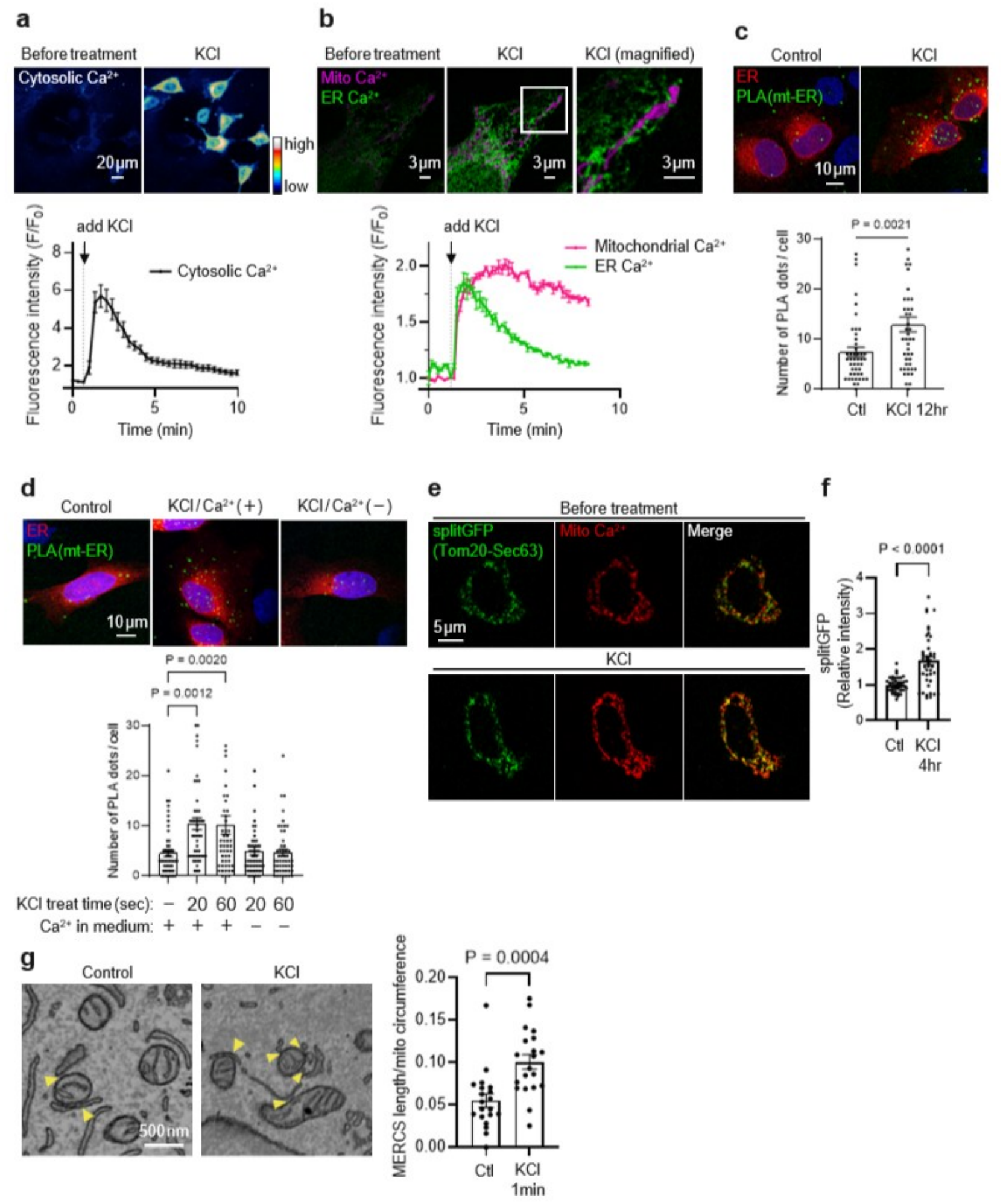
Ca^2+^ influx leads to Ca^2+^-dependent MERCS formation and Ca^2+^ transport from ER to mitochondria. (**a**) Cytosolic Ca^2+^ concentration was monitored by jGCaMP7c in U-2 OS cells. Fluorescent intensity was coded by rainbow pseudo-color. n=10 cells. (**b**) mitochondrial and ER Ca^2+^ levels were monitored by R-CEPIA4mt and G-CEPIA1er, respectively. Graphs are shown as Mean (SEM). n=12 cells. (**c**, **d**) The mitochondria-ER contact sites (MERCS) were detected by proximity ligation assay (PLA), using anti-mCherry and anti-VDAC1 antibodies in U-2 OS cells expressing mCherry targeted to ER membrane. The number of PLA dots in each cell was quantified. (**c**) The cells were fixed before treatment and 12 hours after KCl treatment. n>25 cells. *p*-value by 2-tailed unpaired Welch’s *t* test. Graphs are shown as Mean (SEM). (**d**) The cells were fixed either before treatment, 20 seconds or 60 seconds after KCl treatment, with or without Ca^2+^ in the medium. n > 25. *p*-value by One-way ANOVA, Dunnett. Graphs are shown as Mean (SEM). (**e**) Representative images of splitGFP (Tom20 and Sec63) and mitochondrial Ca^2+^ in U-2 OS cells before and after KCl treatment. (**f**) Quantification of splitGFP fluorescence intensity before and after KCl treatment. n > 40. *p*-value by 2-tailed unpaired Welch’s *t* test. Graphs are shown as Mean (SEM). (**g**) Representative electron micrographs of untreated or KCl-treated U2OS cells. Graph shows quantification of MERCS length normalized to mitochondrial circumference. n = 20 cells. *p*-value by 2-tailed unpaired Welch’s *t* test. Graphs are shown as Mean (SEM).

### Ca^2+^ influx induces mitochondria-ER contacts

The mitochondria-ER contact sites (MERCS) mediate Ca^2+^ transport from the ER to mitochondria ^3^. Motivated by the transient increases in cytosolic and ER Ca²⁺ levels and a sustained mitochondrial Ca²⁺ elevation after excessive Ca^2+^ influx (Fig. 1a, b and Extended Data Fig. 1a, b), we observed the dynamics of MERCS after KCl treatment. We employed the proximity ligation assay (PLA), a method for visualizing protein-protein interactions in close proximity (∼ 40 nm), to detect the MERCS in fixed cells ^19^. We found that the MERCS were increased after the excessive Ca^2+^ influx (Fig. 1c). This increase was suppressed in Ca^2+^-free medium, confirming their dependence on Ca^2+^ (Fig. 1d). Consistently, employing a splitGFP-based MERCS detection method, in which one half of GFP is anchored to the ER and the other half to the mitochondria, we observed irreversible reconstitution of splitGFP when the mitochondria and ER are close proximity in living cells ^20,21^ and detected an increased splitGFP signal after KCl treatment (Fig. 1e, f). Notably, the overlap between splitGFP signals and mitochondrial Ca²⁺ signals was increased after KCl treatment (Fig. 1e and Extended Data Fig. 1c), suggesting that Ca^2+^-induced MERCS are associated with high Ca^2+^ regions in mitochondria. Next, we used “MERCdRED cell”, which is a clonal cell line stably expressing dimerization-dependent fluorescent protein (ddFP) ^22^, in which one of the fluorescent protein pairs is targeted to the ER and the other one to the mitochondria, enabling reversible measurement of MERCS dynamics in living cells ^23^. Consistently, we observed KCl-dependent increase in ddFP fluorescent signal, and this increase was suppressed by BAPTA-AM, a cell-permeable Ca^2+^ chelator (Extended Data Fig. 1d) ^24^, suggesting KCl-induced MERCS formation is dependent on Ca^2+^. Furthermore, using scanning electron microscopy (SEM), we visualized the ER and mitochondrial membranes and quantitatively analyzed the contact sites. Consistent with observations obtained by PLA and split fluorescent protein-based reporters, the size of MERCS, defined as the fraction of the outer mitochondrial membrane (OMM) associated with the ER membrane (≤5 pixels; 25 nm), was significantly increased after KCl treatment (Fig. 1g). These results suggest that excessive Ca^2+^ influx triggers MERCS formation by Ca^2+^-dependent manner.

### Ca^2+^ transport from the ER to mitochondria is necessary for maintaining cytosolic Ca^2+^ at the basal levels and the cell survival after excessive Ca^2+^ influx

To investigate the role of increased MERCS after excessive Ca^2+^ influx, we inhibited the mitochondria-ER tethering by knockdown of PDZD8, an ER-localized protein that tethers the ER and mitochondria (Fig. 2a, b) ^7^. The knockdown of PDZD8 had the strongest effect on mitochondrial Ca²⁺ after KCl treatment, markedly suppressing its increase (Fig. 2c). Notably, cytosolic Ca^2+^ concentration was markedly elevated by the PDZD8 knockdown after excessive Ca^2+^ influx (Fig. 2c). These results suggest that MERCS mediate Ca^2+^ transfer from the ER to mitochondria upon excessive Ca^2+^ entry into the cell and that this Ca^2+^ transport is essential to maintain cytosolic Ca^2+^ at basal levels. Furthermore, we found that PDZD8 knockdown induces cell death after excessive Ca^2+^ influx (Fig. 2d). Consistently, knockdown of another MERCS tethering ER protein VAPB ^6^ also showed a tendency toward suppressing mitochondrial Ca^2+^ accumulation and induced cytosolic Ca^2+^ overload and cell death after KCl treatment (Extended Data Fig. 3a-c). These results suggest that the MERCS-dependent Ca^2+^ transport is essential for cell survival and maintaining cytosolic Ca^2+^ at basal levels upon excessive Ca^2+^ influx into the cytosol.

**Fig. 2.**
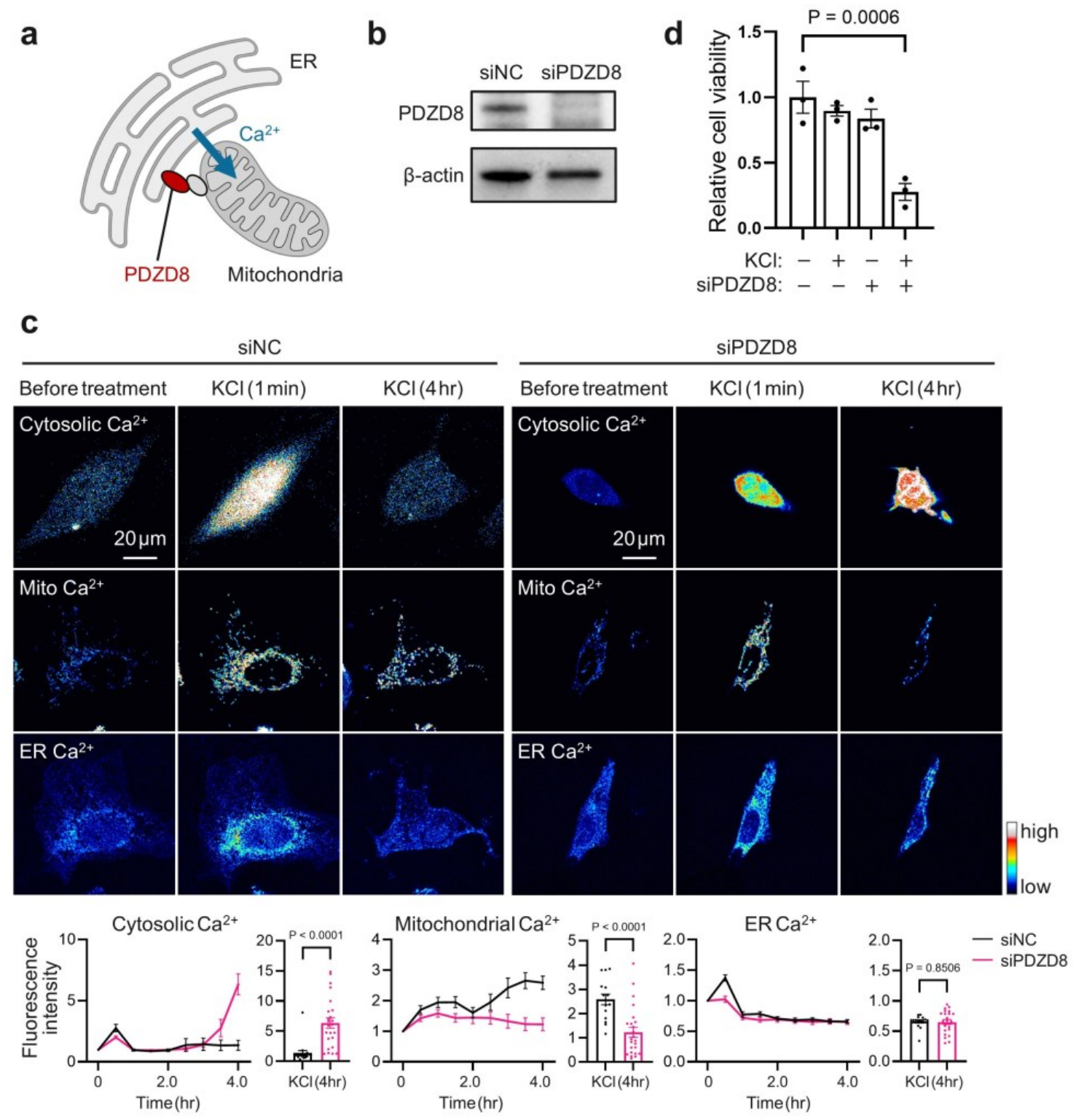
Ca^2+^ transport from the ER to mitochondria was necessary to maintain cytosolic Ca^2+^ at the basal levels and the cell survival after Ca^2+^ influx. (**a**) PDZD8 is the MERCS tethering protein and have critical roles on ER-mitochondria Ca^2+^ transport. Created with BioRender.com. (**b**) PDZD8 protein expression was significantly decreased in U-2 OS cells treated with PDZD8 siRNA (siPDZD8) compared to negative control siRNA treated cells (siNC). (**c**) Ca^2+^ dynamics in cytosol, mitochondria and ER were measured by jGCaMP7c (cytosol), R-CEPIA4mt (mitochondria) and G-CEPIA1er (ER) in U-2 OS treated with negative control siRNA (siNC) or PDZD8 siRNA (siPDZD8) during KCl treatment. n>15. *p*-value by 2-tailed unpaired Welch’s *t* test. Graphs show Mean (SEM) (**d**) Relative cell numbers were quantified in U-2 OS cells treated with siNC or siPDZD8 after 4-hours 100 mM KCl treatment. *p*-value by 2-tailed unpaired Welch’s *t* test. Graphs are shown as Mean (SEM) of 3 biological replicates.

### The proteins that localize to MERCS increase after Ca^2+^ influx

To reveal the molecular basis of the Ca^2+^ influx-dependent MERCS formation, we aimed to identify the proteins that localize to MERCS specifically after excessive Ca^2+^ influx. We used the split-TurboID system ^25^. TurboID is the enzyme that biotinylate proteins nearby (∼10 nm). Half of TurboID was tethered to mitochondrial outer membrane and the other half was targeted to the ER membrane, enabling the reconstitution of TurboID and biotinylation of the proteins at the MERCS only when mitochondria and ER comes closer (∼10 nm) (Fig. 3a, b). Subsequently, the biotinylated proteins were purified using streptavidin beads. Using this strategy, we successfully identified the positive control, the previously reported MERCS localized protein, VDAC (Fig. 3c), confirming the successful extraction of the MERCS proteins. The proteins in biotin-labeled fractions were comprehensively detected with mass spectrometry (Fig. 3d). We compared proteins localized at MERCS in untreated cells and KCl-treated cells (Extended Data Table 1).

**Fig. 3.**
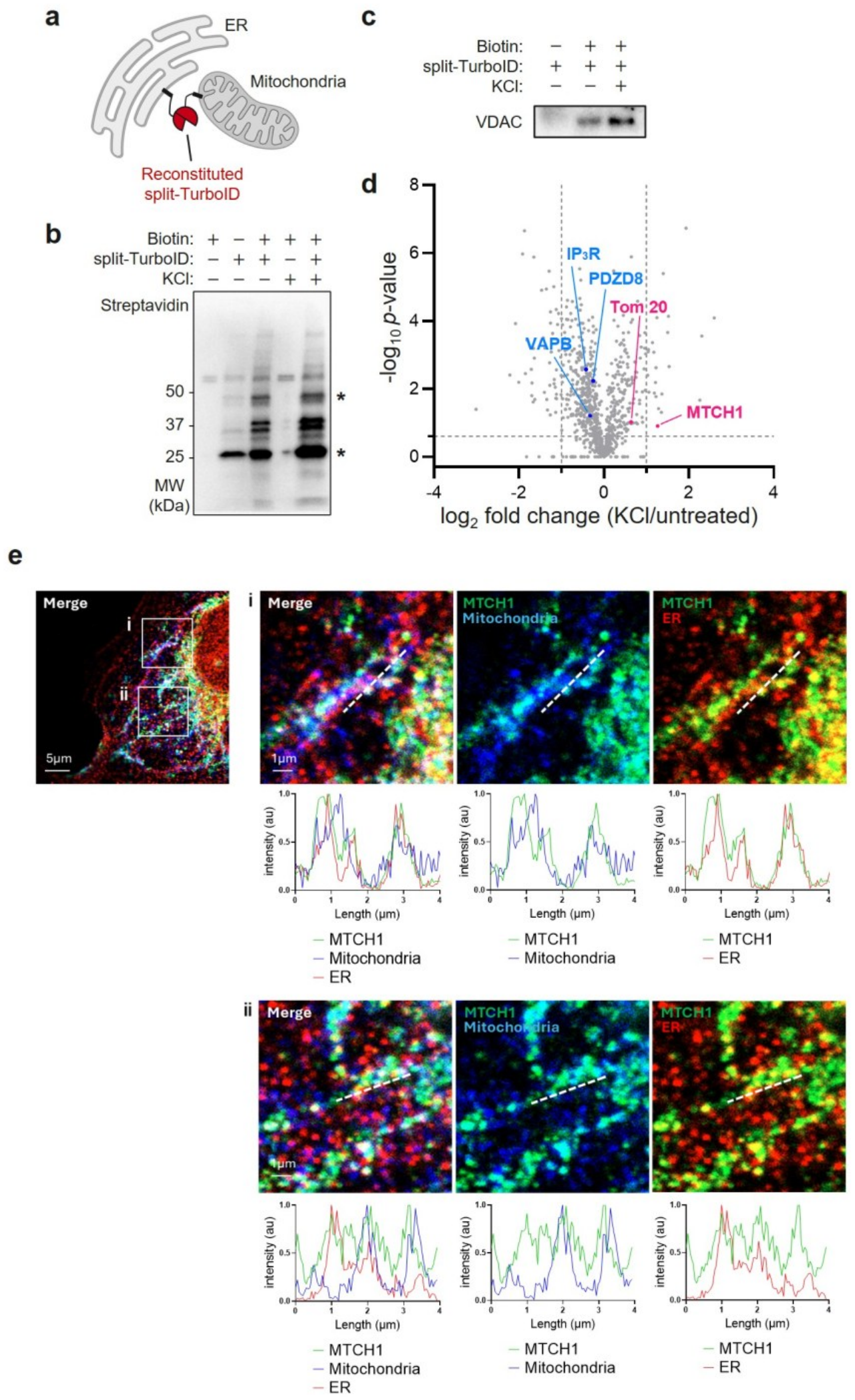
Mitochondrial carrier homolog 1 (MTCH1) localizes to the MERCS. (**a**) split-TurboID is expressed on the mitochondrial outer membrane and ER membrane. The split-TurboID is reconstituted at the MERCS and biotinylates the MERCS proteins. Created with BioRender.com. (**b**, **c, d**) U-2 OS cells stably expressing split-TurboID were treated with biotin for 4 hours with or without KCl. The Biotinylated proteins were enriched from lysates using streptavidin beads, eluted, and analyzed by Western blotting (**b, c**) and LC-MS/MS (**d**). (**b**) Western blotting with antibody against Streptavidin. The asterisk indicates ligase self-biotinylation. (**c**) Western blotting with antibody against VDAC, well-known MERCS resident protein. (**d**) Volcano plots showing statistically significant enrichment of biotinylated proteins derived from KCl treated cells (n=3) over that of untreated cells (n=3). (**e**) Subcellular localization of mStayGold-MTCH1 (Green). Endogenous TOM20 (blue) and endogenous Calnexin (red) were visualized by immunostaining. The fluorescence intensity along the dotted white lines in each area (i, ii) was quantified.

### MTCH1 was identified as a MERCS protein

By proximity-based proteomics, we identified changes of MERCS localized protein (Fig. 3d). Among the 41 proteins enriched more than two-fold (log2 fold change > 1.0) after KCl treatment, 11 proteins were annotated as mitochondrial proteins (PRDX3, MRPS14, ETFB, HINT2, MRPS10, MRPS31, MTCH1, HSPE1, MRPS30, PTCD3 and OAT), and two as an ER protein (P4HA1, SREBF1). Notably, only MTCH1 has been reported to be localized to mitochondrial membranes, whereas the remaining candidates primarily reside in the mitochondrial matrix or ribosome. SREBF1 has been reported to be ER membrane protein, whereas P4HA1 is ER luminal protein. Unlike SREBF1, whose cytosolic domain is cleaved and translocated to the nucleus for gene regulation, MTCH1 is a resident integral protein of the mitochondrial outer membrane. We therefore prioritized MTCH1 as a more plausible candidate for a structural component of MERCS for investigating the molecular mechanisms underlying MERCS formation. Mitochondrial Carrier homolog 1 (MTCH1) is a mitochondrial outer membrane protein containing six transmembrane domains and overexpression induces apoptosis ^26,27^. MTCH1 loss led to ferroptosis mediated by mitochondrial dysfunction including mitochondrial fragmentation, reduced ATP production, and ROS production ^28^. However, to the best of our knowledge, MTCH1’s localization to the MERCS was not previously reported, and its molecular functions are unknown. Here, we observed subcellular localization of MTCH1 by overexpression of fluorescent protein-tagged MTCH1 (mStayGold-MTCH1). The MTCH1 signal overlapped with that of mitochondrial outer membrane protein, Tom20 (Fig. 3e). Moreover, the MTCH1 signal overlapped with the ER signal (Calnexin) (Fig. 3e). These results suggest that MTCH1 is a MERCS localized protein.

### MTCH1 is required to maintain cytosolic Ca^2+^ at basal levels and the cell survival after excessive Ca^2+^ influx

We further examined whether MTCH1 is required for Ca^2+^ influx-dependent MERCS formation and the Ca^2+^ transport from the ER to mitochondria. We employed a MERCdRED cell that enables the reversible detection of MERCS dynamics in living cells ^23^ and found that MTCH1 knockdown significantly decreased Ca^2+^-dependent MERCS formation (Fig. 4a, b). The mitochondrial Ca^2+^ elevation after excessive Ca^2+^ influx was also suppressed by MTCH1 knockdown, although the ER Ca^2+^ levels were unaffected (Fig. 4c). Analogous to the results of the PDZD8 knockdown, cytosolic Ca^2+^ concentration was significantly increased by the MTCH1 knockdown after excessive Ca^2+^ influx (Fig. 4c).

**Fig. 4.**
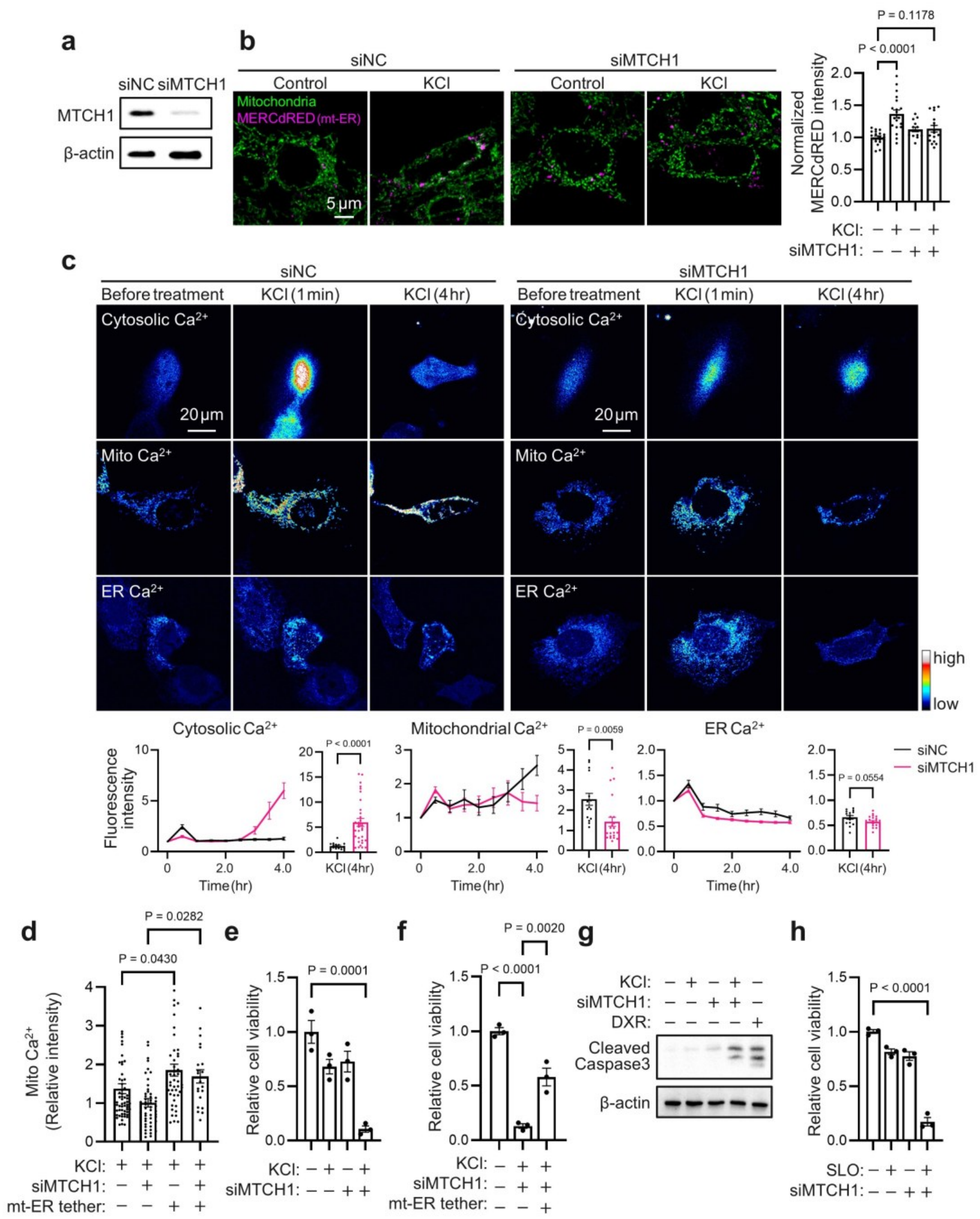
MTCH1 knockdown induces cytosolic Ca^2+^ overload and apoptosis after Ca^2+^ influx. (**a**) MTCH1 protein expression was significantly decreased in U-2 OS cells treated with MTCH1 siRNA (siMTCH1) compared to negative control siRNA treated cells (siNC). (**b**) MERCS were detected with MERCdRED fluorescence (Tomm20-GB/RA-Sec61β) in MEF cells with siNC or siMTCH1 after 1 min after KCl treatment. n > 25. *p*-value by One-way ANOVA, Dunnett. Graphs are shown as Mean (SEM). (**c**) Ca^2+^ dynamics in cytosol, ER and mitochondria were measured by jGCaMP7c (cytosol), G-CEPIA1er (ER), and R-CEPIA4mt (mitochondria) in U-2 OS treated with siNC or siMTCH1 during 4 hours KCl treatment. n > 15. *p*-value by One-way ANOVA, Dunnett. Graphs are shown as Mean (SEM). (**d**) Mitochondrial Ca^2+^ levels were measured by R-CEPIA4mt in U-2 OS cells expressing artificial ER-mitochondria tether or control plasmid, treated with siNC or siMTCH1 during KCl treatment. n > 20. p-value by One-way ANOVA, Dunnett. Graphs are shown as Mean (SEM). (**e**) Relative cell numbers were quantified in U-2 OS cells treated with siNC or siMTCH1 after 4-hours KCl treatment. *p*-value by One-way ANOVA, Dunnett. Graphs are shown as Mean (SEM) of 3 biological replicates. (**f**) Relative cell numbers were quantified in U-2 OS cells expressing artificial ER-mitochondria tether or control plasmid, treated with siNC or siMTCH1 after 4-hours KCl treatment. n = 3 biological replicates. p-value by One-way ANOVA, Dunnett. Graphs are shown as Mean (SEM). (**g**) Protein expression levels of cleaved caspase3 was detected in the cells treated with siNC or siMTCH1 after 4 hours KCl treatment. DNA damage inducer, doxorubicin (DXR) was used as positive control of apoptosis. (**h**) Relative cell numbers were quantified in U-2 OS cells treated with siNC or siMTCH1 after 4-hours SLO treatment. *p*-value by One-way ANOVA, Dunnett. Graphs are shown as Mean (SEM) of 3 biological replicates.

To determine whether this reduced mitochondrial Ca^2+^ increase in MTCH1 knockdown cells depends on ER-mitochondria Ca^2+^ transport via MERCS, we overexpressed an artificial ER-mitochondria tether (splitGFP) to enhance MERCS formation ^20,21^. The overexpression of artificial ER-mitochondria tether partially rescued mitochondrial Ca^2+^ accumulation induced by the combination of KCl and MTCH1 knockdown (Fig. 4d). These results suggest that MTCH1 promotes mitochondrial Ca^2+^ accumulation by physically maintaining Ca^2+^-induced MERCS formation rather than by regulating the activity of ER and mitochondrial Ca^2+^ channels, including IP_3_R and MCU.

Analogous to PDZD8 knockdown, MTCH1 knockdown induced cell death after Ca^2+^ influx, and this cell death was also suppressed by overexpression of the artificial ER-mitochondria tether (Fig. 4e, f). These results suggest that MTCH1-dependent MERCS regulation is required for cell survival after Ca^2+^ influx.

To identify the type of cell death, we examined apoptosis markers and found increased levels of cleaved caspase-3 after excessive Ca^2+^ influx (Fig. 4g), suggesting activation of the apoptosis pathway. Consistently, Q-VD-OPH, a pan-caspase inhibitor, partially suppressed the cell death (Extended Data Fig. 4a). In contrast, although the expression levels of GPX4, a ferroptosis marker protein, was reduced in MTCH1 knockdown cells, the ferroptosis inhibitor, Ferrostatin-1, did not suppress the cell death (Extended Data Fig. 4b, c). In addition, the necroptosis inhibitor, 7-Cl-O-Nec1, had almost no effect on cell viability (Extended Data Fig. 4c). These results suggest that the combination of KCl treatment and MTCH1 knockdown induces primarily caspase-dependent apoptosis.

In addition to Ca^2+^ influx, KCl treatment can induce osmotic stress through changes in ion concentration. To exclude this possibility, we examined cell viability using Bay K8644, a voltage-dependent Ca^2+^ channel opener ^29^. Consistent with the KCl treatment, the combination of Bay K8644 treatment with either PDZD8 or MTCH1 knockdown significantly impaired cell survival (Extended Data Fig. 4d). Furthermore, cell death induced by the combination of KCl treatment with either PDZD8 or MTCH1 knockdown was suppressed by treatment with BAPTA-AM, a Ca^2+^ chelator (Extended Data Fig. 4e). These results suggest that the reduced cell viability induced by the combination of KCl treatment with either PDZD8 or MTCH1 knockdown are dependent on Ca^2+^ influx.

Next, we hypothesized that cytosolic Ca^2+^ overload triggers cell death via the protein that is activated by Ca^2+^. To test this hypothesis, we examined the effect of a Calpain 1 inhibitor, because Calpain 1 is a cell death-inducing protease which is activated by cytosolic Ca^2+^ increase ^30^. Calpain 1 inhibitor partially suppressed cell death induced by the combination of KCl and MTCH1 knockdown (Extended Data Fig. 4f). These results are consistent with our hypothesis that cell death was induced by cytosolic Ca^2+^ overload by reduced MERCS.

To explore the physiological significance of MTCH1-mediated MERCS formation, we focused on plasma membrane damage as a stimulus that induces excessive Ca^2+^ influx because plasma membrane damage occurs in various physiological and pathological conditions and contributes to several disease-associated conditions including muscular dystrophy and cellular senescence ^31,32^. Consistent with the results of KCl treatment, the combination of Streptolysin O (SLO), a pore-forming toxin that induces plasma membrane damage, with MTCH1 knockdown induced cell death (Fig. 4h). These results suggest that MTCH1-mediated MERCS formation is necessary for cell survival during plasma membrane damage. Altogether, we conclude that MTCH1 is a MERCS localized protein that regulates Ca^2+^-dependent MERCS formation, Ca^2+^ transports from the ER to mitochondria, and is necessary for cell survival after excessive Ca^2+^ influx (Extended Data Fig. 4g)

## Discussion

In the previous study, the role of MERCS in facilitating Ca^2+^ transfer between ER and mitochondria is well-established ^33^ and various tethering proteins including MFN2, PTPIP51, VDAC, and FKBP8 in mitochondria, and VAPB, IP_3_R, and PDZD8 in the ER were identified ^6–10^. However, the mechanisms and functions of the MERCS assembly and disassembly in response to cellular stress conditions remained elusive. Here, we show that excessive Ca^2+^ influx induces MERCS formation. This Ca^2+^-induced MERCS is regulated by MTCH1 and is essential for maintaining Ca^2+^ homeostasis and cell viability during excessive Ca^2+^ influx. These results highlight a previously unrecognized mechanism underlying MERCS regulation and the critical roles of MERCS for cell survival during excessive Ca^2+^ influx.

Ca^2+^ is a critical second messenger in diverse cellular processes including fertilization, muscle contraction, and neurotransmitter release. Beyond these physiological responses, excessive Ca²⁺ influx occurs under several pathological condition including plasma membrane damage and hyperexcitation of neurons and leads to cellular dysfunction and death. However, the precise adaptive mechanisms to excessive Ca^2+^ influx are not fully understood. Here, we show that MTCH1-mediated MERCS formation is essential for cell survival after excessive Ca^2+^ influx and plasma membrane damage, suggesting its potential roles in various physiological and pathological conditions. Plasma membrane damage occurs frequently in mechanically stressed tissues including skeletal muscle and cardiac tissue, and proper Ca^2+^ handling is crucial for cellular recovery from plasma membrane damage ^31,32,34^. In addition, MTCH1 is expressed in various cell types, including neuronal cells, cardiomyocytes, skeletal muscle myocytes, and skin fibroblasts ^35,36^. Altogether, we suggest that MTCH1 may be involved in a rapid adaptive response to excessive Ca^2+^ influx in these mechanically stressed tissues.

Furthermore, dysregulation of Ca^2+^ homeostasis and MERCS formation has been implicated in various age-related pathological conditions including cellular senescence, neurodegeneration, and metabolic disorder ^11,33,37,38^. Notably, MTCH1 has been identified as a upregulated gene in the transcriptome analysis of senescent astrocytes ^39^. Therefore, MTCH1-mediated MERCS regulation might be important in these age-related phenotypes. Enhanced MTCH1 function may suppress Ca^2+^-dependent apoptosis in mechanically stressed tissues but could potentially lead to mitochondrial Ca^2+^ overload and senescence. Conversely, MTCH1 inhibition might facilitate the elimination of damaged or senescent cells by cytosolic Ca^2+^ overload and apoptosis, which may contribute to the development of novel senotherapeutic strategies.

A limitation of this study is that Ca²⁺ dynamics were monitored using intensiometric Ca²⁺ indicators, whose fluorescence intensity can be influenced by changes in cell or organelle geometry. Future studies using ratiometric Ca²⁺ indicators with internal normalization will be important to more convincingly evaluate Ca²⁺ dynamics.

Mitochondrial Ca^2+^ uptake may contribute to cellular protection via multiple mechanisms. Primarily, it should support cell viability by reducing cytosolic Ca^2+^ levels and thereby preventing activation of calpain-dependent apoptotic signaling. This interpretation is consistent with our finding that the loss of viability in MTCH1-knockdown cells after KCl treatment was suppressed by a calpain inhibitor (Extended Data Fig. 4f). In addition, elevated Ca^2+^ levels within mitochondria may enhance ATP production, which could further support cell survival. Regulation of mitochondrial morphology, such as increased fission, may also occur downstream of elevated mitochondrial Ca^2+^ levels. These possibilities should be investigated in future studies.

Furthermore, the mechanism by which Ca^2+^ regulates MTCH1 and MERCS formation remains uncertain. We have not determined whether Ca^2+^ directly binds to and regulates MTCH1, or whether this regulation is mediated through other protein(s). In addition, it is still unknown whether Ca^2+^ uptake into the ER is a prerequisite for the increase in MERCS. Our findings open new avenues for future research aimed at addressing these questions.

Overall, our results highlight a previously unrecognized mechanism of cellular adaptation to excessive Ca^2+^ influx through MTCH1-mediated dynamic regulation of MERCS. Given that excessive Ca^2+^ influx leads to cellular dysfunction and cell death in various pathological conditions, our findings may serve as a basis for future studies for pathological conditions associated with Ca^2+^ dysregulation including hyperexcitation of neurons, ischemia/reperfusion injury, and plasma membrane damage.

## Methods

### Cell culture

U-2 OS (ATCC) cells were cultured in McCoy’s 5A (Modified) Medium. WI-38 (RIKEN), MERCdRED cells and Lenti-X 293T (Takara) cells were cultured in Dulbecco’s Modified Eagle’s Medium (DMEM). All media were supplemented with 1% penicillin and streptomycin, 1% glutamate, and 10% heat-inactivated Fetal Bovine Serum (FBS). Cells were cultured at 37℃ in a humidified atmosphere of 5% CO_2_. Ca^2+^ influx was induced by adding 100-150 mM potassium chloride (KCl) or 100-150 μM Bay K8644 to the culture or imaging medium. Plasma membrane damage was induced by 100 μM Streptolysin O (SLO). Cells were treated with the following inhibitors: Q-VD-OPH (10 μM), 7-Cl-O-Nec1 (100 μM), Ferrostatin-1 (1 μM), Calpain inhibitor I EST (1 μM), BAPTA-AM (1 μM). For the control of osmotic stress, 200 mM sorbitol was added to the imaging medium where indicated. For isosmotic membrane depolarization, a high-K+/low-Na+ medium was used, in which sodium chloride (NaCl) was partially replaced with KCl. The high-K+/low-Na+ medium contained the following components at final concentrations (in mM): KCl, 100; NaCl, 10; D-glucose, 5.6; KHCO3, 4.2; CaCl2, 1.8; MgCl2, 0.8; and KH2PO4, 0.5.

### Vector construction

The plasmid vectors for this study were acquired from Addgene, synthesized by Integrated DNA Technologies (IDT), or assembled using the NEBuilder HiFi DNA Assembly (NEB). Standard DNA manipulation techniques were utilized for plasmid preparation and handling.

### Transfection

For transfection of U-2 OS cells, cells were seeded about 24 hours before transfection. Cells were transfected with 4 μg/mL polyethylenimine (PEI) and 400ng-1.2μg/mL plasmid DNA for 30-180 minutes, washed, and released into a fresh medium. Live cell imaging was performed 24-48 hours post-transfection in Fluorobrite DMEM (Invitrogen) or DMEM Calcium free (Nacalai). All media were supplemented with 1% penicillin and streptomycin, 1% glutamate, and 10% heat-inactivated Fetal Bovine Serum (FBS). Following plasmids were used in this study. Ca^2+^ imaging: pCAG G-CEPIA1er, pCMV R-CEPIA3mt, pGP-CMV-jGCaMP7c variant 1513. splitTurboID: pLX304 CMV OMM-FKBP-V5-sTurboID (N), pLX208 CMV sTurboID (C)-HA-FRB-ERM. PLA and ICC: pCMV-mCherry-yUBC6, pCMV-mCherry-KDEL, pEF1a-mStayGold-MTCH1 MERCdRED: pCAG_Tom20-ggsgx4-GB-P2A-RA-ggsgx3-Sec61b. splitGFP: pcDNA3.1_Tom20N-3xFLAG-GFP1-10, pcDNA3.1_Sec63N-V5-GFP11. For lentivirus-mediated transduction, lentivirus was produced by transfecting Lenti-X 293T cells (Takara) with plasmids including the virus vector (600 ng/mL), pCAG-HIVgp (300 ng/mL) and pCMV-VSVG-RSV-Rev (300 ng/mL) with PEI (6 μg/mL). After 24 hours incubation, cells were washed and released into a fresh medium containing forskolin. Gene expression from CMV promoters was enhanced by forskolin (10 μM), potent activator of adenylate cyclase. After two days incubation, the medium containing the produced virus was harvested. The virus particles were then purified through filtration and concentrated using a Lenti-X Concentrator (Takara).

For the virus transduction process, the target cells (U-2 OS) were incubated for 24 hours in the medium containing the purified virus and polybrene (4 μg/mL), a cationic polymer to enhance viral entry into cells.

For siRNA-mediated knockdown experiments, 27-mer Dicer-substrate short interfering RNA (DsiRNA, iDT) was transfected with RNAiMAX transfection reagent (Thermo Fisher Scientific). Target sequences are follows.

PDZD8 siRNA (hs.Ri.PDZD8.13.3) UGCAUCUAAAGUACCACAGAUACAA.

VAPB siRNA (hs.Ri.VAPB.13.3) GUCACCACCAACCUAAAGCUUGGCA.

Human MTCH1 siRNA (hs.Ri.MTCH1.13.3) GCUUCUUCACCUACGCCAAGUACAT.

Mouse MTCH1 siRNA (mm.Ri.Mtch1.13.3) AACACUAAUUUUCUUAUACAAGGGT.

### Ca^2+^ imaging

For live imaging experiments, 4 compartmented 35-mm glass bottom dishes (CELLview Cell Culture Dish with Glass Bottom, Greiner) were used. Cells were cultured in Fluorobrite DMEM (Invitrogen) or DMEM Calcium free (Nacalai). The calcium-free medium was supplemented with 10% heat-inactivated fetal bovine serum (FBS), which contributed approximately 0.2 mM Ca²⁺. Therefore, this condition is referred as low Ca²⁺ medium throughout the manuscript.

For Ca^2+^ imaging, cells were either transfected with genetically encoded calcium indicators (GECIs). Imaging was performed with 63x (1.4 NA) oil objective on a TCS SP8 confocal microscope (Leica). The Ca^2+^ dynamics were tracked with three-stack images around the focal plane. The following excitation/emission wave lengths were used: jGCaMP7c (488 nm/498–550 nm); G-CEPIA1er (488 nm/498–550 nm); R-CEPIA3mt (561 nm/570–770 nm) ^40,41^.

For the quantification, z stack images were summed up by Z projection tools (sum slices). Each cell’s entire area was selected using ROI selection tools in ImageJ (NIH), and average fluorescent intensities of whole cell were measured as F values. Time course changes in F/F_0_ values were plotted in the graphs and were calculated as (F divided by F_0_), where F_0_ is the average of 5-10 frames before KCl stimulation.

### Visualization of mitochondria-ER contact sites in live cell

For splitGFP analysis, U-2 OS cells were transfected with split-GFP (Tom20/Sec63). For MERCdRED analysis, we used MERCdRED cell, which is a mouse embryonic fibroblast (MEF) cell line stably expressing dimerization-dependent fluorescent protein (ddFP). One half of ddFP was fused with Tomm20 and another half was fused with Sec61β (Tomm20-GB/RA-Sec61β).

Imaging was performed with 63x (1.4 NA) oil objective on a TCS SP8 confocal microscope (Leica). Images were analyzed in each focal plane. Before measuring intensity, MERCdRED fluorescent signal on the mitochondria signal were extracted. Fluorescent intensities of each dot were measured in ImageJ (NIH).

### Immunocytochemistry (ICC)

Cells were fixed with 4% paraformaldehyde (PFA) and permeabilized with 0.1-0.2% Triton X-100. Cells were then washed with PBS, blocked with Blocking One Histo (Nacalai) at room temperature, and incubated with primary antibodies (Supplementary Table 1) for 1 hour at room temperature. or overnight at 4°C. This was followed by incubation with secondary antibodies for 1 hour at room temperature.. DNA staining was performed using NucBlue Live ReadyProbes Reagent (Thermo Fisher Scientific). Fluorescence images were captured using TCS SP8 confocal microscope (Leica), confocal microscope LSM900 (Zeiss) and Axiovert wide-field microscope (Zeiss).

### Proximity Ligation Assay (PLA)

U-2 OS cells were transfected with pCMV-mCherry-yUBC6 to label ER membrane. Cells grown on glass bottom dishes were fixed with 4% PFA and incubated with primary antibodies. The Duolink proximity ligation assay kit (Sigma) was used to quantify protein-protein interactions in proximity at less than 30 nm. Two primary antibodies made in different species (rabbit, mouse) were used to recognize two proteins in mitochondrial outer membrane and ER membrane. Anti-VDAC antibody (rabbit, ab15895) for mitochondrial outer membrane and anti-mCherry antibody (mouse, ab125096) for ER membrane were used. The following steps including incubation with Duolink PLA probe, ligase, polymerase, and wash between each step were performed as the manufacturer’s instruction.

### Electron microscopy

U-2 OS cells were fixed in 2.5% glutaraldehyde (Electron Microscopy Sciences, cat. no. 16620-P) prepared in McCoy’s 5A medium for 1 hour at 37 °C, 1 minute after 100 mM KCl treatment. Following fixation, cells were washed with 0.1 M phosphate buffer (0.02 M sodium dihydrogen phosphate dihydrate and 0.08 M disodium hydrogen phosphate), scraped, and collected in 0.2% BSA/0.1 M phosphate buffer, followed by centrifugation at 820 × *g*. The resulting pellets were embedded in 2% low-melting agarose (MP Biomedicals) prepared in 0.1 M phosphate buffer and sectioned into 150 µm slices using a vibratome (VT1000S, Leica). Sections were post-fixed in a mixture of 1% osmium tetroxide (Electron Microscopy Sciences, cat. no. 19150) and 1.5% potassium ferrocyanide (Fujifilm Wako, cat. no. 161-03742) in 0.05 M phosphate buffer for 30 minutes, rinsed three times with H_2_O water, and then incubated in 1% thiocarbohydrazide (Sigma-Aldrich, cat. no. 223220) for 5 minutes. After three additional rinses with H_2_O, samples were treated with 1% osmium tetroxide in water for 30 minutes. Sections were rinsed twice with H_2_O at room temperature and three times with H_2_O at 50 °C, followed by incubation with Walton’s lead aspartate solution (0.635% lead nitrate [Sigma-Aldrich, cat. no. 203580] and 0.4% aspartic acid [Sigma-Aldrich, cat. no. A9256], adjusted to pH 5.2) at 50 °C for 20 minutes.

Dehydration was carried out through a graded ethanol series (5 minutes in 50% ethanol on ice, 15 minutes in 70% on ice, 10 minutes in 90%, 5 minutes in 95% ethanol at room temperature), followed by four washes in 100% ethanol for 5 minutes each. Samples were then infiltrated with a 1:1 mixture of ethanol and Plain resin for 16 hours, followed by incubation in 100% Plain resin (Nisshin-EM, cat. no. 395) for 2.5 hours. Resin polymerization was performed at 70 °C for 6 days. Ultrathin sections (50 nm) were cut with a diamond knife (Ultra 45, DiATOME) on an ultramicrotome (UC7, Leica) and collected on cleaned silicon wafer strips. Images were acquired on a field-emission scanning electron microscope (JSM-IT800SHL, JEOL) at 1 kV accelerating voltage, 5 kV specimen voltage, 392 pA probe current, 1280 × 960 pixel resolution, 6.1 mm working distance, 6.4 × 4.8 µm field of view (pixel size: 5 nm), and 5.33 µs dwell time, using a scintillator backscattered electron detector operated in beam deceleration mode.

### Quantification of MERCS size in electron micrographs

Mitochondrial regions were segmented semi-automatically using empanada software^42^, and adjacent ER membranes were manually annotated. MERCS were defined as the overlap between mitochondrial circumference pixels and the ER mask dilated by 5 pixels (city-block; gap ≤5 pixels; 25 nm), as previously described^10^. Quantification was performed on 20 cells for both control and KCl-treated conditions.

### Western blotting

Protein samples were loaded on SDS-PAGE gels (Mini-PROTEAN TGX Precast Gels, Bio-Rad) and transferred to polyvinylidene difluoride (PVDF) membranes using the Trans-Blot Turbo system (Bio-Rad). Membranes were blocked with Bullet Blocking One (Nacalai) for 5 minutes, followed by incubation with primary antibodies (Supplementary Table 1) for 1 hour at room temperature or overnight at 4°C. After five brief rinses with Milli-Q water and a 5-minute wash with TBS-T, the membranes were incubated with HRP-conjugated secondary antibodies for 1 hour at room temperature. Images were acquired using a Chemidoc system (Bio-Rad) with ECL chemiluminescent detection reagent (Cytiva) or SuperSignal West Atto Ultimate Sensitivity Substrate (Thermo Fisher Scientific).

### Split-TurboID and mass spectrometry analysis

The proteomic analysis of the ER-mitochondria contact sites was conducted following the protocol previously described ^25^. U-2 OS cells were transduced with two split-TurboID constructs: pLX304 CMV OMM-FKBP-V5-sTurboID (N) and pLX208 CMV sTurboID (C)-HA-FRB-ERM using lentivirus-mediated transduction. Cells were incubated with biotin (50 μM) with or without KCl (75 mM) for 4 hours. Biotinylated proteins at ER-mitochondria contact sites were purified using Pierce Streptavidin Magnetic Beads (Thermo Fisher Scientific).

Protein samples were processed using standard streptavidin pulldown procedures. Briefly, 300 μg of protein was incubated with pre-washed streptavidin beads in RIPA buffer at 4°C for 1 hour. After sequential washing steps with RIPA buffer, KCl, Na2CO3, and urea solutions, proteins were eluted in loading buffer containing biotin and DTT. For mass spectrometry, bead-bound proteins were digested with trypsin, reduced with DTT, and alkylated with iodoacetamide. Peptides were desalted using C18 columns and analyzed on an Orbitrap Fusion Lumos mass spectrometer (Thermo Fisher Scientific). Proteome data was analyzed with Proteome Discoverer (Thermo Fisher Scientific) using label free quantification (LFQ) method with Swiss-Prot database (UniProt). For the preparation of the volcano plot, protein amounts were normalized by the ratio of individual proteins abundance to the total protein amounts in each sample. Proteomes data sets of untreated cells and cells subjected to Ca^2+^ influx were compared to determine the proteomic changes at the ER-mitochondria contact sites in response to Ca^2+^ influx.

### Statistics and reproducibility

Data analysis was performed using GraphPad Prism 10 and Microsoft Excel 365. Sample sizes were determined based on standard practices in the field and previous publications in similar experimental settings. No explicit power calculations were performed. For all experiments, exact sample sizes and number of independent biological replicates are indicated in the corresponding Figure legends and supplementary information.

For microscopy experiments, image fields were randomly selected to avoid bias. All quantitative analyses of microscopy data were performed on unprocessed images. Statistical significance was determined using two-tailed Student’s *t* test for pairwise comparisons and one-way ANOVA followed by Tukey’s post-hoc test for multiple comparisons. For the comparison of Pearson’s correlation coefficient value of before treatment image and after KCl treatment image, non-parametric test (Kolmogorov-Smirnov test) was performed.

Data collection and analysis were not performed blindly to the experimental conditions. No data points were excluded from the analyses.

## Data availability

All data are available in the main text or the supplementary materials.

## General

We are grateful to S. Sugiyama and all lab members of Membranology unit for the discussion and critical reading of the manuscript. We are grateful for the help and support provided by Dr. Koji Koizumi from the Scientific imaging section of Core Facilities at OIST. We also thank Dr. Yoshitoshi Hirao and Dr. Zacharie Taoufiq for the technical help of mass spectrometry analysis. Microscopic observation, mass spectrometry analysis, and DNA sequencing were performed at the Scientific imaging section, Instrumental Analysis Section, and Sequencing section at OIST, respectively.

## Author Contributions Statement

Conceptualization: KS

Methodology: KS, KN, SAI, YM, YH, KK, RI

Resources: MERCdRED constructs and MERCdRED cells were originally made by KN, SAI and YH. MERCdRED experiments were assisted by KN, SAI, and YH in experimental design.

Investigation: KS, EA, RI

Formal analysis: KS, EA, RI

Funding acquisition: KS, YM, KK

Project administration: YM, KK

Supervision: KK

Writing – original draft: KS, KK

Writing – review & editing: KS, KN, SAI, YM, YH, KK, EA, RI

---

**Extended Data Fig. 1.**
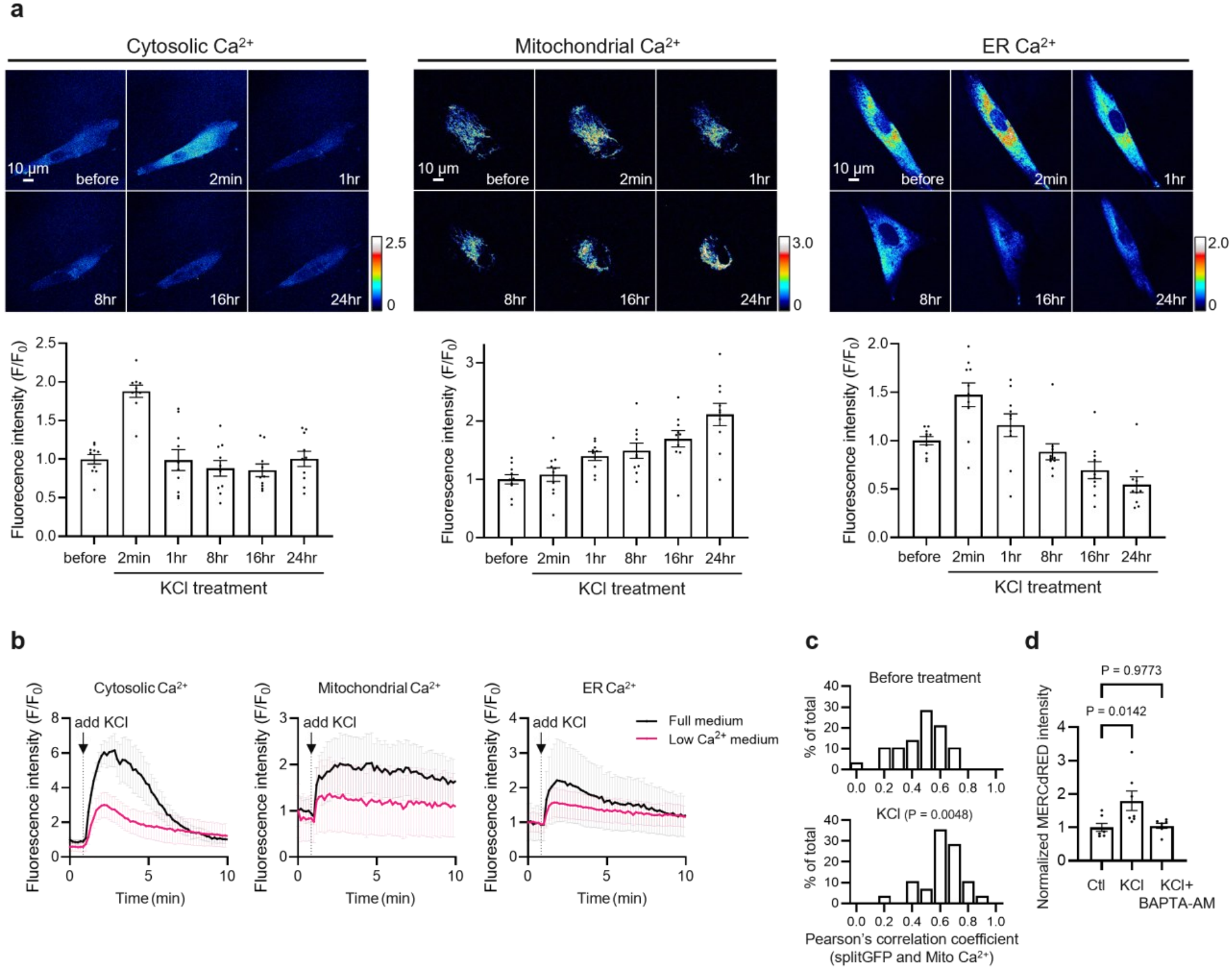
Ca^2+^ influx into cytosol induces MERCS formation and Ca^2+^ transport from ER to mitochondria. (**a**) Ca^2+^ dynamics in WI-38 cells were tracked by genetically encoded Ca^2+^ indicators with KCl treatment for 24 hours. A time series of fluorescent images showing cytosolic, mitochondrial, ER Ca^2+^ levels measured by jGCaMP7c, R-CEPIA4mt and G-CEPIA1er, respectively. Fluorescent intensity was coded by rainbow pseudo-color. Ca^2+^ dynamics were quantified. Graphs are shown as Mean (SEM). n>10 cells. (**b**) Cytosolic, mitochondrial, ER Ca^2+^ levels measured by jGCaMP7c, R-CEPIA4mt and G-CEPIA1er, respectively, in U-2 OS cells. Ca^2+^ dynamics were compared between full medium and low concertation Ca^2+^ medium. Graphs are shown as Mean (SEM). n>5 cells. (**c**) Colocalization analysis between splitGFP signals (indicating MERCS) and mitochondrial Ca^2+^ signals after KCl treatment, demonstrating preferential formation of new contact sites at regions of high Ca^2+^ concentration. Pearson’s correlation coefficient value was obtained by ImageJ Coloc 2 plugin. Pearson’s correlation coefficient value of before treatment image and after KCl treatment image were plotted as histogram and statistically compared with Kolmogorov-Smirnov test. n>25. (**d**) The mitochondria-ER contact sites (MERCS) were detected by MERCdRED cell, which is a clonal cell line stably expressing ddFP, enabling reversible measurement of MERCS dynamics in living cells. The intensity of MERCdRED foci in each cell was quantified. n>10 cells. *p*-value by One-way ANOVA, Dunnett. Graphs are shown as Mean (SEM).

**Extended Data Fig. 2.**
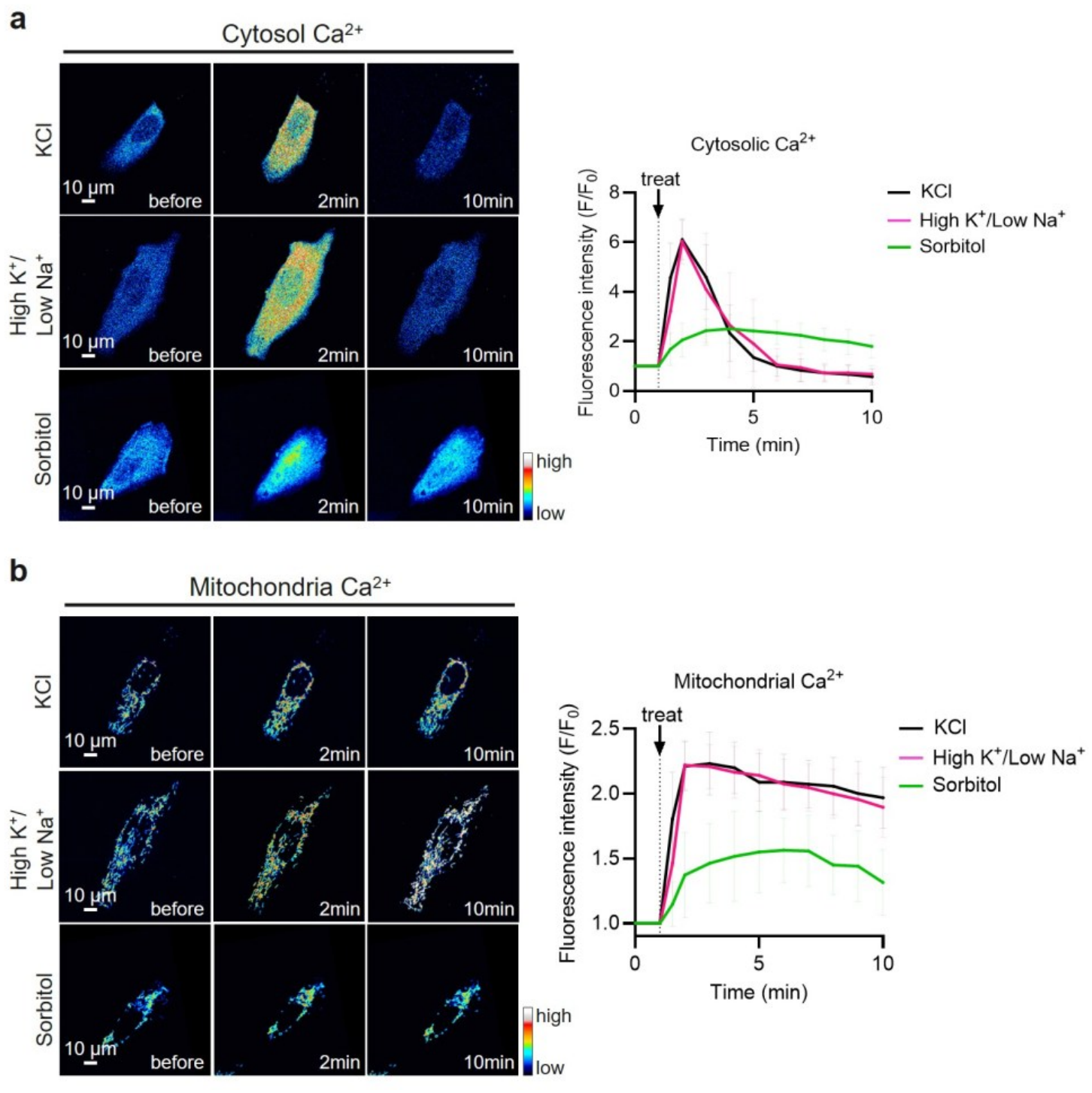
KCl-dependent Ca²⁺ influx into the cytosol and mitochondria cannot be fully attributed to osmotic stress. (a, b) Cytosolic (a) and mitochondrial (b) Ca^2+^ dynamics in U-2 OS cells monitored by genetically encoded Ca^2+^ indicators following KCl, High K⁺/Low Na⁺ medium, or sorbitol treatment for 10 minutes. Time-series fluorescent images showing Ca2+ levels. Fluorescent intensity was coded by rainbow pseudo-color. Graphs are shown as Mean (SEM). n=40 cells.

**Extended Data Fig. 3.**
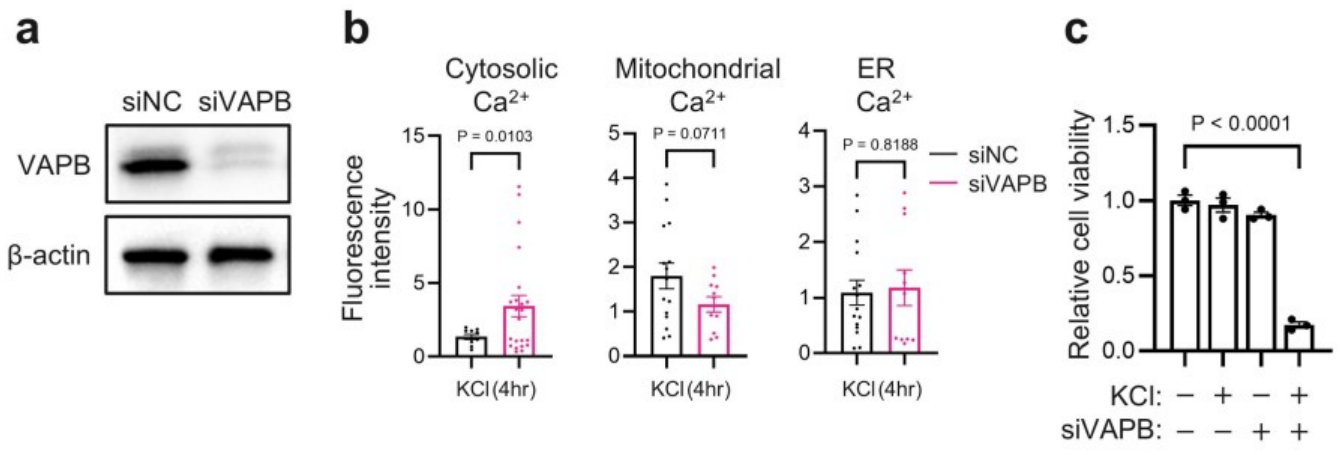
The Ca^2+^ transport from the ER to mitochondria mediated by VAPB was necessary to maintain cytosolic Ca^2+^ at the basal level and the cell survival after Ca^2+^ influx. (**a**) VAPB protein expression was significantly decreased in U-2 OS cells treated with VAPB siRNA (siVAPB) compared to negative control siRNA treated cells (siNC). (**b**) Ca^2+^ dynamics in cytosol, mitochondria and ER were measured by jGCaMP7c (cytosol), R-CEPIA4mt (mitochondria) and G-CEPIA1er (ER) in U-2 OS treated with negative control siRNA (siNC) or VAPB siRNA (siVAPB) during KCl treatment. n>10. *p*-value by 2-tailed unpaired Welch’s *t* test. Graphs show Mean (SEM) (**c**) Relative cell numbers were quantified in U-2 OS cells treated with siNC or siVAPB after 4-hours 100 mM KCl treatment. *p*-value by One-way ANOVA, Dunnett. Graphs are shown as Mean (SEM) of 3 biological replicates.

**Extended Data Fig. 4.**
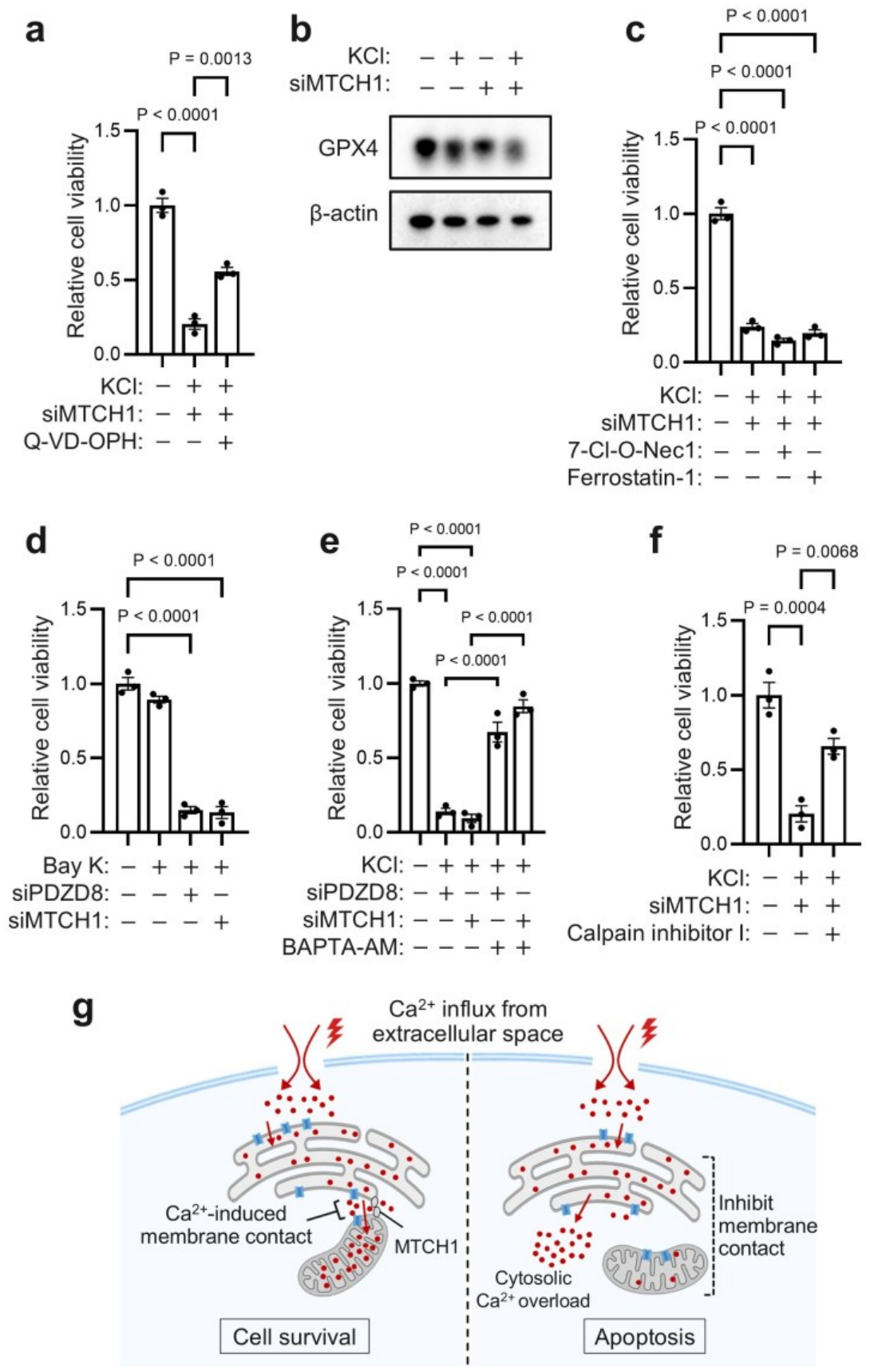
Characterization of cell death pathway induced by Ca^2+^ influx and MTCH1 or PDZD8 knockdown. (**a**) Relative cell numbers were quantified in U-2 OS cells treated with negative control siRNA (siNC) or MTCH1 siRNA (siMTCH1) after 4-hours 100 mM KCl treatment, with or without 10 μM Q-VD-OPH (pan-caspase inhibitor). *p*-value by One-way ANOVA, Dunnett. Graphs are shown as Mean (SEM) of 3 biological replicates. (**b**) Western blot analysis of GPX4 protein expression, a ferroptosis marker, in U-2 OS cells treated with siNC or siMTCH1. (**c**) Relative cell numbers were quantified in U-2 OS cells treated with siNC or siMTCH1 after 4-hours 100 mM KCl treatment, with or without necroptosis and ferroptosis inhibitors (10 μM 7-Cl-O-Nec1 or 1 μM Ferrostatin-1). *p*-value by One-way ANOVA, Dunnett. Graphs are shown as Mean (SEM) of 3 biological replicates. (**d**) Relative cell numbers were quantified in U-2 OS cells treated with siNC, siMTCH1, or siPDZD8 after 4-hours treatment with 100 μM Bay K8644. *p*-value by One-way ANOVA, Dunnett. Graphs are shown as Mean (SEM) of 3 biological replicates. (**e**) Relative cell numbers were quantified in U-2 OS cells treated with siNC, siMTCH1, or siPDZD8 after 4-hours 100 mM KCl treatment, with or without 1 μM BAPTA-AM. *p*-value by One-way ANOVA, Dunnett. Graphs are shown as Mean (SEM) of 3 biological replicates. (**f**) Relative cell numbers were quantified in U-2 OS cells treated with siNC or siMTCH1 after 4-hours 100 mM KCl treatment, with or without 10 μM Calpain inhibitor I. *p*-value by One-way ANOVA, Dunnett. Graphs are shown as Mean (SEM) of 3 biological replicates. (**g**) Graphical summary illustrating the role of MTCH1 in Ca^2+^ homeostasis and cell survival. Created with BioRender.com.

