## Supplementary Table for "Ca^2+^ influx induces mitochondria-ER contact formation by MTCH1 to maintain Ca^2+^ homeostasis and cell viability"

*Corresponding author. Email: keiko.kono@oist.jp (K.K.); suda.kojiro@gmail.com (K.S.)

**Supplementary Table 1.**

Antibody used in this study.

| **Antibodies** | **Catalog No** | **Species** | **Source** |
| --- | --- | --- | --- |
| Anti-PDZD8 antibody | HPA015716 | Rabbit | Atlas Antibodies |
| Anti-MTCH1/PSAP antibody | ab230006 | Rabbit | Abcam |
| Anti Tom20 (F-10) | SC-17764 | Mouse | Santa Cruz Biotechnologies |
| Anti-VDAC1/Porin antibody | ab15895 | Rabbit | Abcam |
| VAPB antibody | 66191-1-IG | Mouse | Proteintech |
| HRP-conjugated Streptavidin | SA00001-0 |  | Proteintech |
| Cleaved Caspase-3 (Asp175) | 9664 | Rabbit | Cell Signaling Technology |
| Anti-Glutathione Peroxidase 4 antibody | ab125066 | Rabbit | Abcam |
| Anti-beta Actin antibody [AC-15] | ab6276 | Mouse | Abcam |
| Anti-mCherry antibody [1C51] | ab125096 | Mouse | Abcam |
| Anti-Calnexin antibody | ab22595 | Rabbit | Abcam |
